# Chromatin accessibility and rewired transcription factor circuits govern adhesion in *Candidozyma auris*

**DOI:** 10.64898/2026.12.09.772649

**Authors:** Juliet A E Anku, Jackson R Rapala, Ajay J Larkin, Darian J Santana, Teresa R O’Meara

**Affiliations:** Department of Microbiology and Immunology, University of Michigan Medical School; Ann Arbor MI 48109 USA; Gilbert S. Omenn Department of Computational Medicine and Bioinformatics, University of Michigan Medical School; Ann Arbor MI 48109 USA; Department of Pharmacy and Pharmaceutical Sciences, St. Jude Children’s Research Hospital, Memphis, Tennessee, USA

## Abstract

*Candidozyma auris* outbreaks are driven by its ability to colonize diverse surfaces. We previously demonstrated that the adhesin Scf1 is required for surface attachment and for virulence, but the transcriptional regulation of this novel adhesin remained unknown. Here, we defined the regulatory circuitry controlling *SCF1* and find that it differs from the adhesion circuitry of *C. albicans* on multiple levels. ATAC-seq revealed that chromatin accessibility at the *SCF1* promoter varies between high and low adhesive strains. RNA-seq and qRT-PCR implicated Tup1 as a repressor of *SCF1* expression, yet deletion of other putative subunits of the Tup1 complex suggested that the complex composition is rewired in *C. auris*. Using systematic deletion of transcription factors, we observed that transcription factors canonically governing adhesion in *C. albicans* do not do so in *C. auris*, with the single exception of Efg1. Efg1 regulation of adhesion varied in a strain-dependent manner, either acting as a repressor or an activator depending on genetic background. Efg1 also appears to function independently of the PKA cascade, although the PKA regulator Bcy1 does contribute to adhesion. Together, these results reveal extensive rewiring of the regulatory circuits governing adhesion in *C. auris* and provide an example of how a novel gene is integrated into existing genetic circuitry.

## MAIN

The fungal pathogen *Candidozyma auris* was first reported in Japan in 2009 from the ear of a 70-year-old patient ^1^. Since then, isolates have been identified from around the world, arising from six distinct phylogeographic clades ^2^, and spreading in hospitals due to persistent colonization of patient skin and fomite-mediated transmission ^3–7^. Isolates have been collected from multiple body sites, but invasive infections are often associated with indwelling medical devices like catheters ^1,8–10^. Attachment of cells to these abiotic surfaces predicates infection and is mediated by cell-surface adhesin proteins ^11–13^. This initial attachment is also an essential first step in the formation of biofilms, which engender both persistence and transmission.

The *C. auris* genome encodes 12 putative adhesins homologous to members of the *ALS* and *IFF/HYR* gene families, which have been implicated in the adhesion of the related species *Candida albicans* to diverse substrates. Our previous study also identified *Surface Colonization Factor (SCF1)*, a novel and *C. auris-*specific adhesin, that is necessary and sufficient for robust attachment of *C. auris* cells to substrates, for biofilm formation *in vitro* and *in vivo,* and for virulence ^12^. The adhesive ability of *C. auris* isolates was tightly positively correlated with transcriptional control of *SCF1*, despite diverse genetic backgrounds. Importantly, overexpression of *SCF1* was sufficient to convert a low-adherence strain into a high adherence strain with increased pathogenesis, indicating that transcriptional control of *SCF1* is sufficient for attachment and virulence. Together, this indicates that transcriptional control of Scf1 is a major determinant of adherence and pathogenic potential.

Novel genes can arise via a myriad of mechanisms, but for these new genes to be functional, they need to be incorporated into existing regulatory networks ^14^. The intergenic region upstream of *SCF1* is larger than its neighboring genes, which is reminiscent of the unusually large promoter of the *FLO11* adhesin in *S. cerevisiae*^15^. In the model yeast, the *FLO11* promoter is regulated by multiple conventional transcription factors and through both nucleosome repositioning and direct histone methylation epigenetic mechanisms, allowing for fine-tuned expression and population-level heterogeneity^16^. The origins of the *SCF1* gene are unknown, and therefore our research of the regulatory circuitry controlling *SCF1* serves as a case study to understand how genes can be integrated into existing transcriptional networks.

Here, we demonstrate that *C. auris* employs epigenetic and transcriptional regulators to regulate *SCF1* expression and adhesion. We found that most known canonical regulators of adhesion and their interactors in *C. albicans* do not regulate *SCF1*-mediated adhesion in C. *auris*. Instead, we identified that Efg1 regulates *SCF1* expression, but the directionality of the regulation depends on strain background. While Efg1 is known to be activated by protein kinase A (PKA) in *Candida albicans*, we do not observe this regulatory relationship in *C. auris.* Additionally, we observed a strain-dependent role for Bcy1, the regulatory subunit of PKA, in controlling adhesion. When examining transcription factor function across species, we show that complementation of the *C. auris* Δ*efg1* deletion with the *C. albicans EFG1* allele rescues the adhesion defect without regulating the expression of *SCF1,* instead through coordinated regulation of other adhesins in the genome. Together, these data suggest that the control of adhesion programs in *C. auris* are rewired compared to *C. albicans,* and that there is strain-dependent transcriptional control of *SCF1* in *C. auris.* In contrast to *C. albicans* where adhesion is coupled to hyphal morphogenesis, *C. auris* does not form distinct or true hyphae, and thus the selective pressures on these organisms may be different. As an ortholog of *SCF1* is not present in *C. albicans,* this might provide an explanation for why this regulation appears rewired. By identifying regulatory pathways that can be targeted, this knowledge may provide additional pathways to prevent attachment and colonization during *C. auris* outbreaks.

## Results

### Adhesion is regulated through Tup1 mediated chromatin accessibility

*Candidozyma auris* isolates exhibit a large variation in their capacity to adhere to polymer substrates ^12^. We observe this variation both between strains in different clades as well as between strains within the same clade. To examine the mechanisms of adhesion regulation, we focused on two related clade I isolates, AR0382 and AR0387, that have ∼200 coding SNPs and a limited set of indels and genomic rearrangements. We employed a flow cytometric adhesion assay to measure adhesion in these strains and observed a significant difference in adhesion to polystyrene (Fig. 1A). *SCF1* is a *C. auris*-specific adhesin that mediates attachment to polymer surfaces, and the transcription of this gene is tightly correlated with adhesive capacity ^12^. The expression of *SCF1* was also significantly higher in the high-adherent AR0382 strain relative to AR0387 (Fig. 1B). However, the source of this difference between strains was unknown and the 6 kb region upstream of the open reading frame has no variants between strains.

**Figure 1:**
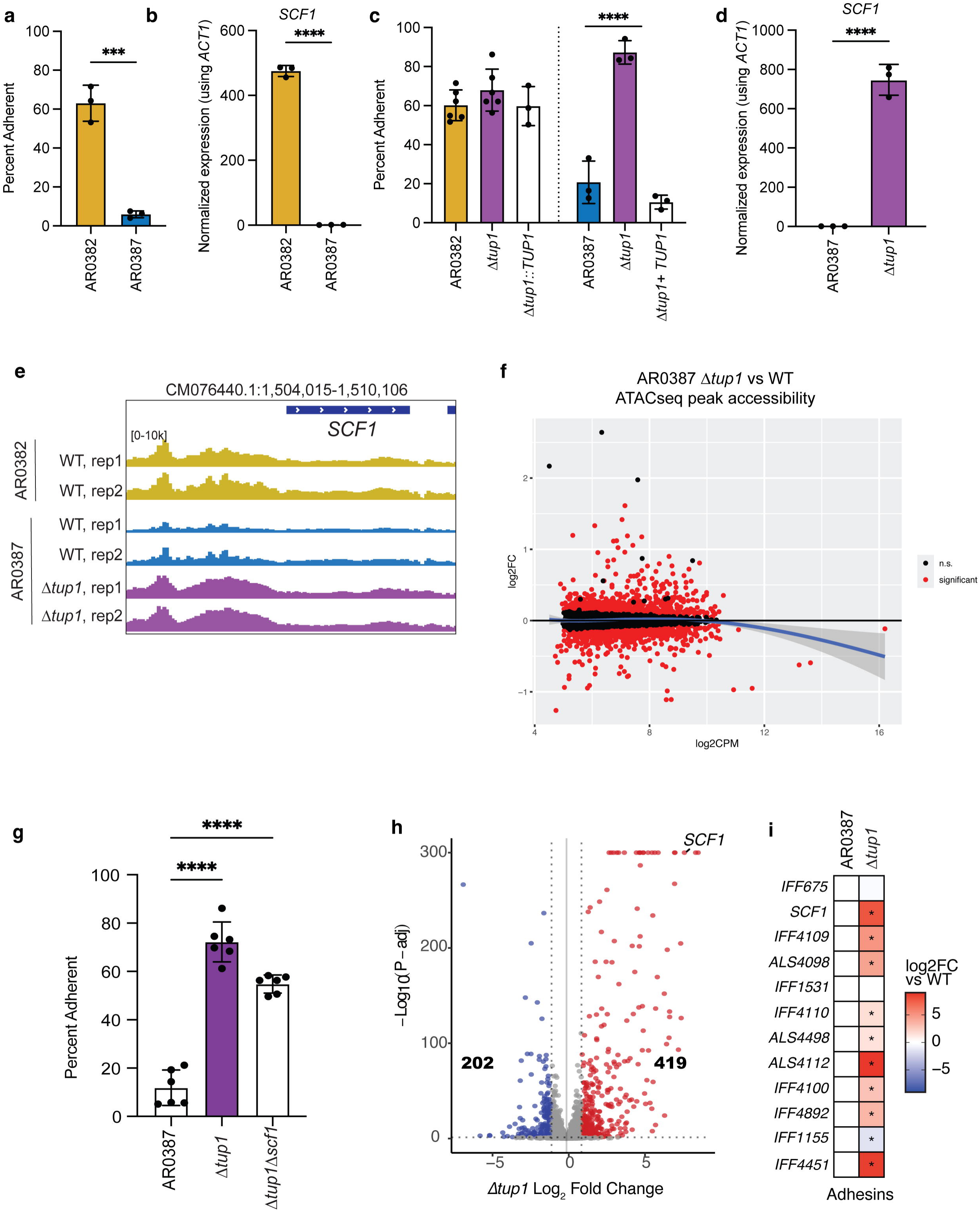
Adhesion is regulated through Tup1 mediated chromatin accessibility. **A,** Clade I isolates, AR0382 (high adherent strain) and AR0387 (low adherent strain) vary in adhesion to polystyrene. **B,** *SCF1* expression Is higher in AR0382 compared to AR0387 as measured by qRT-PCR. **C,** Deletion of Tup1 in AR0387 leads to an alleviation of repression in adhesion. Adhesion of Δ*tup1* and complement strains in AR0382 and AR0387. Mutant strain was complemented with genomic integration of the *TUP1* gene in AR0382 and using an episome carrying the *TUP1* gene in AR0387. **D,** Deletion of Tup1 results in an increase in *SCF1* expression compared to AR0387 measured by qRT-PCR. **E,** AR0382 (yellow) has more accessible chromatin at the *SCF1* locus compared to AR0387 (blue). Deletion of Tup1 (purple) in AR0387 leads to increased chromatin accessibility at the *SCF1* locus. **F,** Comparison of genome wide accessibility regions between Δ*tup1* and AR0387. **G,** Deletion of Scf1 in the Tup1 mutant in AR0387 led to decrease in adhesion. **H,** Volcano plot showing differentially regulated genes in Δ*tup1* mutant compared to AR0387. **I,** Heatmap showing differences in adhesin expression between Δ*tup1* mutant compared to AR0387. (**A,C,G**), Isolates were incubated with polystyrene microspheres for 1h, fixed and adhesion measured via flow cytometry. **(B,D),** qRT-PCR. **(E,F)** ATAC-seq. Error bars represent SD of n=3 three biological replicates. Significance was determined by student’s t-test or one-way ANOVA with Bonferroni’s post hoc test or **G**) one-way ANOVA with Dunnett’s post hoc test, compared to the parental strain. *p ≤ 0.05; **p ≤ 0.01; ***p ≤ 0.005; ****p<0.0001; ns p > 0.05.

We previously showed that a T-DNA insertion in *SWI1,* a component of the SWI/SNF chromatin remodeling complex, significantly reduced adhesion in the high adherence AR0382 background ^12^. Therefore, we hypothesized that the variability in *SCF1* expression in these two closely related strains may be due to differences in chromatin accessibility at the *SCF1* promoter. To assess global chromatin accessibility, we performed ATAC-seq on the AR0382 (high adherent) and AR0387 (low adherent) strains. We observed increased accessibility at the *SCF1* promoter in the AR0382 (high adherent) strain compared to the AR0387 (low adherent) strain (Fold change: 0.545, less accessible in AR0387, p-value= 9.83e-6, FDR = 0.00997) (Fig. 1E, Supplementary Fig. S1). Importantly, very few additional sites were called as significantly differentially accessible peaks (FDR ≤ 0.05) between these two isolates, other than a region upstream of B9J08_002668, and at the region containing *WOR2*/*RBA1*, which is absent from the AR0382 (high adherent) strain^17^ (Supplementary Fig. S1, Supplementary Table S1). This highlights the specific chromatin-based regulation of the *SCF1* locus between AR0382 and AR0387.

Tup1 is a common transcriptional repressor that is known to antagonize Swi1 for chromatin remodeling by regulating the positioning of nucleosomes over promoters to limit accessibility of transcriptional machinery ^18–20^. It can recruit histone deacetylases to remove acetyl marks, inhibit functions of the mediator complex, and prevent binding of RNA polymerase II to promoters ^18,20^. This repositioning plays a role in regulating adhesins in *C. albicans* ^19,21–23^, and we hypothesized that the function would be conserved across species. To investigate the role of Tup1 in regulating *SCF1* expression, we generated individual deletion mutants of *TUP1* in both AR0382 (high adherent) and AR0387 (low adherent) backgrounds. We observed an increase in adhesion in the Δ*tup1* mutants in AR0387 that was restored with complementation (Fig. 1C), consistent with Tup1 acting as a repressor of adhesion in *C. auris*. We then measured *SCF1* expression using qRT-PCR and observed an increase in *SCF1* expression in the Δ*tup1* mutant in the AR0387 (low adherent) strain background (Fig. 1D). To assess global chromatin accessibility, we performed ATACseq on the AR0387 Δ*tup1* mutant and observed broad changes in chromatin accessibility (Fig. 1F, Supplementary Table S1) that were distinct from the AR0382 background, suggesting that the difference in these two strains was not simply due to alteration in Tup1 activities.

To test whether the increase in adhesion in the Δ*tup1* mutant was entirely attributable to the de-repression of *SCF1*, we deleted *SCF1* in the Δ*tup1* mutant in the AR0387 low adherent background. The Δ*scf1*Δ*tup1* mutant had reduced adhesion compared to the Δ*tup1* single mutant, however, it was not restored to the level of the AR0387 parent strain (Fig. 1G), which suggests that the release of adhesion repression we observe in the Δ*tup1* strain cannot be explained by only Scf1. The observed global increase in chromatin accessibility in the Δ*tup1* strain (Fig. 1F) is consistent with Tup1 having a global role in gene regulation, including additional adhesins beyond *SCF1* ^20–22^. Therefore, we performed RNA-sequencing of the AR0387 parental and Δ*tup1* strain and observed 621 differentially regulated genes (Fig. 1H), including many of the other adhesins (Fig. 1I) (Supplementary Table S2). The coordinated increase in expression of these adhesins is likely to confer the increased attachment phenotype of this strain. Together, this suggests that Tup1 plays a global role in chromatin remodeling in *C. auris*, including at multiple adhesin genes, but leaves open the specific regulator of Scf1.

### The Tup1 complex composition and regulation of adhesion are rewired in *C. auris*

The Tup1 protein is known to form a complex with Cyc8/Ssn6 in *C. albicans* and *S. cerevisiae;* in *C. albicans* this complex represses genes involved in various processes including yeast to hyphal transition and the response to farnesol ^20,22,24^. To assess if Cyc8 works with Tup1 in *C. auris*, we created deletions of Cyc8 in both AR0387 (low adherent) and AR0382 (high adherent) strains. However, deleting *CYC8* did not result in increased adhesion in either strain (Fig. 2A). Despite no changes in adhesion, the *Δcyc8* mutant in AR0382 (high adherent) strain had a 50% decrease while in the AR0387 (low adherent) strain, the mutant had a 5-fold increase in *SCF1* expression (Fig. 2C). This increase in expression in AR0387 is not to the same degree as the baseline expression of *SCF1* in AR0382. We next investigated the role of Nrg1, a DNA binding protein, in repression of adhesion because it has been shown in *C. albicans* to interact with the Tup1 complex to repress specific target genes ^22,24^. Deleting Nrg1 in either AR0382 or AR0387 again did not impact adhesion or *SCF1* expression (Fig. 2B,C), suggesting that Nrg1 is not involved in regulation of Scf1 in *C. auris.* Therefore, we sought to identify other proteins that could interact with Tup1. Another protein known to interact with Tup1 independently of Cyc8 is Tcc1 (Tup1 complex component) ^25^. Deleting Tcc1 phenocopied the Δ*tup1* mutant strain and increased adhesion in both AR0387 and AR0382 and significantly increased *SCF1* expression (Fig. 2D, E), suggesting it is involved in adhesion repression in *C. auris*. To investigate if Tcc1 was acting in concert with Tup1 to repress the same genes, we performed RNA-seq on the Δ*tcc1* mutant (Fig. 2F, Supplementary Table S3). Consistent with the adhesion phenotypes of each mutant strain, we see that deleting either Tup1 or Tcc1 led to an increase in *SCF1* transcript abundance, as well as an increase in the expression of the adhesins *IFF4100, IFF4892, IFF4451, IFF4109,* and *ALS4112* ^12,26^ (Fig 2F, G). However, when comparing the overall transcriptomes of each mutant, we see only moderate correlation (Pearson r = 0.483, p < 0.001, n = 5523 genes) (Fig 2H, Supplementary Table S4). These data suggest Tup1 is a broad regulator and Tcc1 is involved in co-regulating only a subset of the Tup1 regulon, with most *TCC1* regulated genes also regulated by *TUP1*. Together, this data suggests that the Tup1 interacting partners are re-wired in *C. auris,* and that diverse individual interactions are contributing to adhesion.

**Figure 2:**
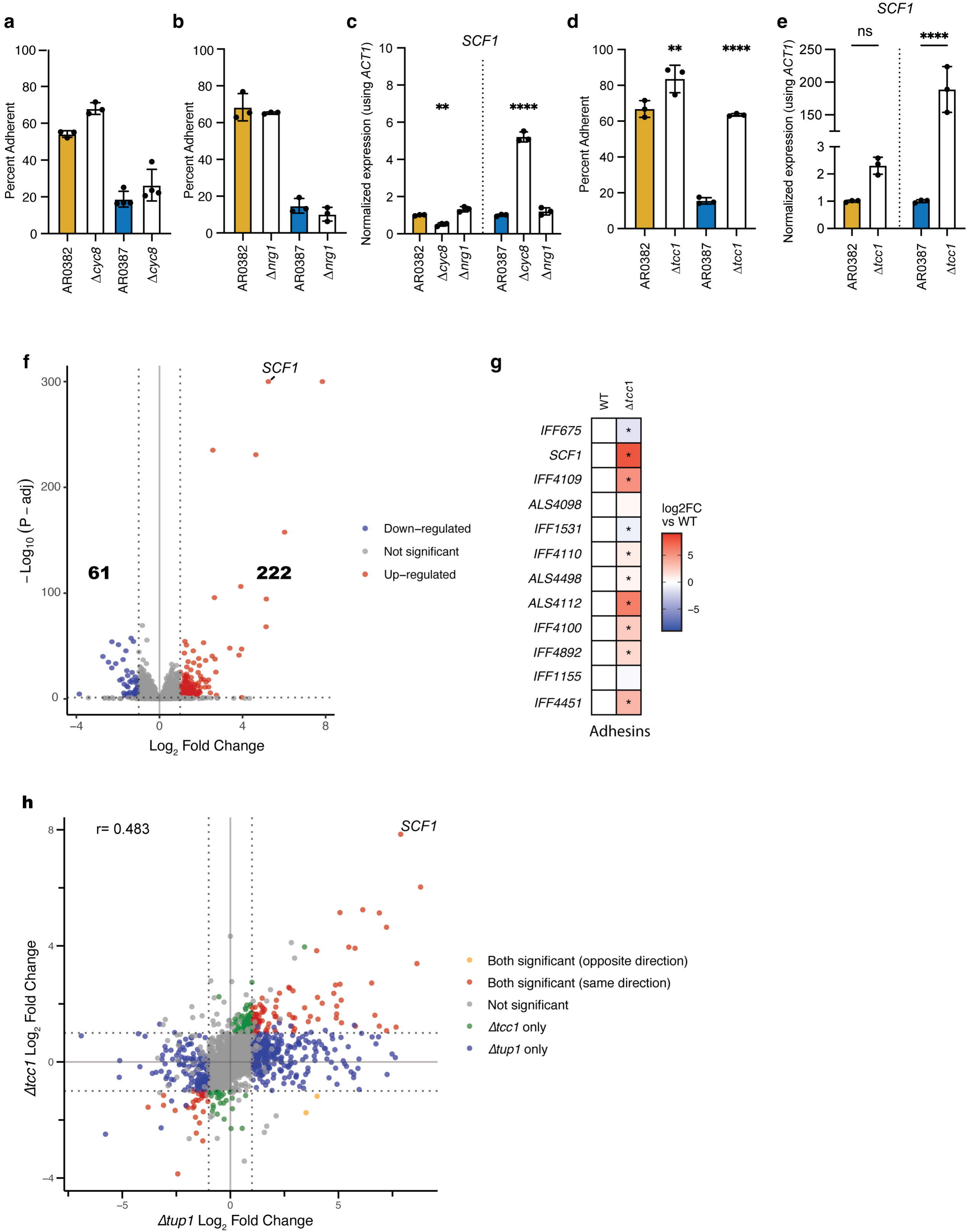
The Tup1 complex composition and regulation of adhesion are rewired in *C. auris.* (**A-B**), Deletion of Tup1 interactors do not lead to an adhesion effect in either AR0382 or AR0387. **A,** Deletion of Cyc8. **B,** Deletion of Nrg1. **C,** qRT-PCR of *SCF1* expression in Δ*cyc8* and Δ*nrg1* mutants in AR0382 and AR0387. **D,** Tcc1 represses adhesion in both AR0382 and AR0387. **E,** Deletion of Tcc1 results in increased expression of *SCF1* in AR0382 and AR0387. **F,G,** Tcc1 regulates many genes including *SCF1* and *ALS4112*. **H,** Correlation between Tcc1 and Tup1 regulons. **(A,B,D),** Adhesion assay. **(C,E),** qRT-PCR of mutants compared to AR0382 and AR0387**. (F-G),** RNA-seq of mutants compared to AR0387 (WT). Data is expressed as mean + SD of n=3 or more biological replicates. Significance was determined by comparing groups to the parental strain using one-way ANOVA with Šidák’s post hoc test. **\*p** ≤ **0.05;** **p ≤ 0.01; ***p ≤ 0.005; ****p<0.0001; ns p > 0.05.

### Efg1 regulates *SCF1* expression and adhesion

Most epigenetic regulators, including the SWI/SNF and Tup1 complexes, do not interact directly with DNA and instead mediate regulation through changes in chromatin structure that allow for different accessibility by the DNA-binding transcription factor proteins. Therefore, we wanted to identify any DNA binding transcription factors that are involved in regulating the expression of *SCF1* and adhesion in *C. auris*. We hypothesized that transcription factors and regulators involved in the expression of adhesins in *C. albicans* would also regulate adhesion in *C. auris,* and were especially interested in the *WOR4, UME6* and *GFC1* transcription factors that showed differential expression in the Δ*tup1* mutant strain (Supplementary Table 2). To investigate the role of these proteins, we generated individual deletions of *WOR4*^27,28^*, UME6*^27,29^, *BCR1*/*GFC1*^30,31^, in addition to *CZF1*^27,32,33^*, RIM101*^23,33^*, FLO8*^34^*, EFH1*^33,35,36^*, WOR1*^23^*, CPH2*^27^*, BRG1*^27^*, CUP9*^24,37^*, MIG1*^38^*, ROB1*^39–41^ and *EFG1*^23,27,33,42,43^ in both the Clade I AR0382 (high adherent) and AR0387 (low adherent) strains.

In the AR0382 high adherent background, the most significant adhesion defect was in the Δ*efg1* mutant strain (Fig. 3A), with potentially minor roles for Efh1 and Mig1. *SCF1* transcripts were reduced by approximately 50% in the Δ*cph2* mutant, and by roughly 30% in the Δ*rim101* mutant (Fig. 3B); however, none of these reductions in *SCF1* expression were sufficient to impair adhesion. In contrast, the ∼95% reduction in *SCF1* expression seen in the Δ*efg1* mutant was associated with a marked adhesion defect, suggesting that a near-complete loss of *SCF1* transcript is required to reduce adhesion in the AR0382 background. The adherence defects observed in Δ*efh1* and Δ*mig1* were not accompanied by significant changes in *SCF1* expression, indicating that these transcription factors may contribute to adhesion through Scf1-independent mechanisms.

**Figure 3:**
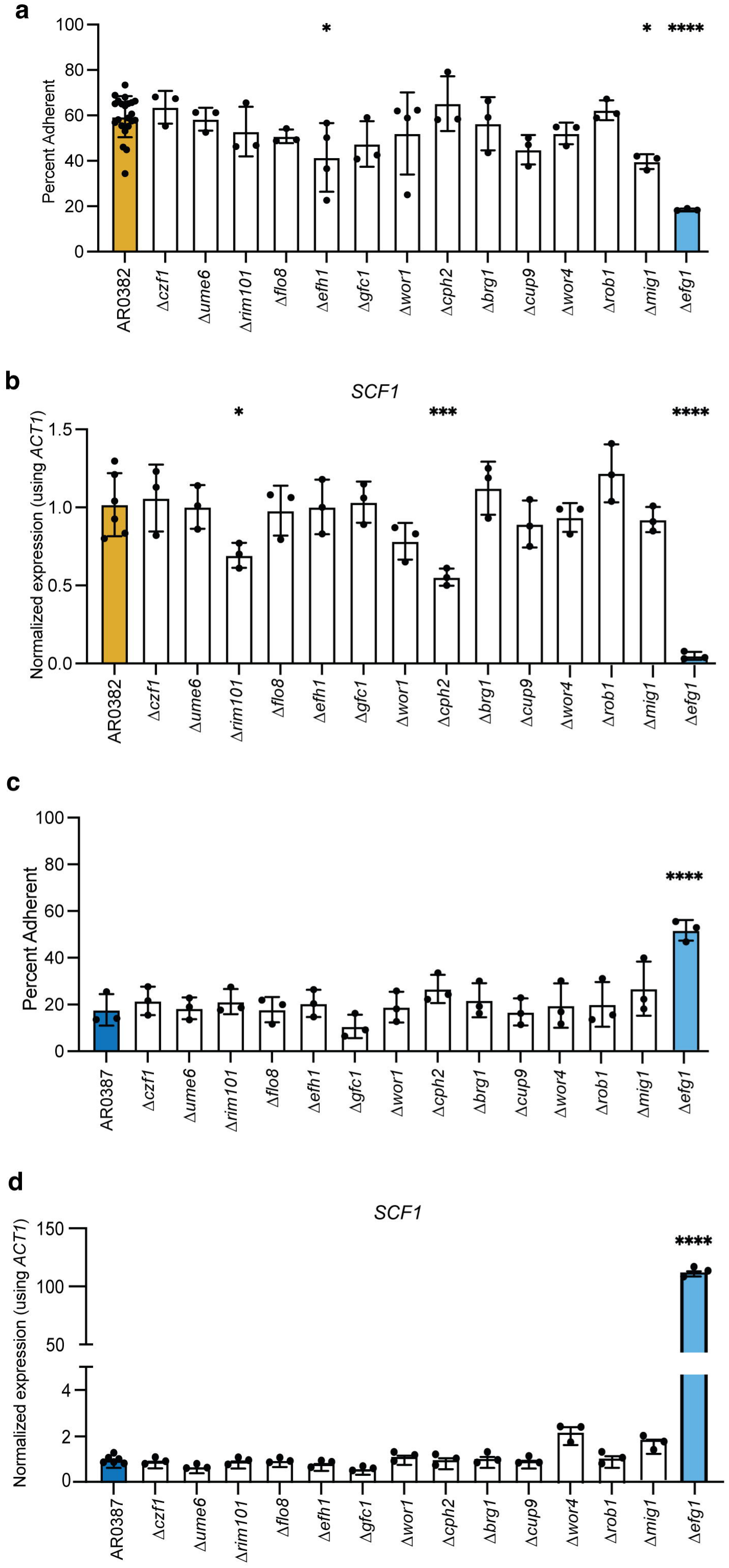
Canonical regulators from *C. albicans* do not regulate adhesion in *C. auris*. **A,** Adhesion of individual transcription factor mutants in *C. auris* compared to the AR0382 parental strain. **B,** Transcript abundance of *SCF1* in transcription factor mutants compared to AR0382 (WT). **C,** Adhesion of individual transcription factor mutants in *C. auris* compared to the AR0387 parental strain. **D,** Transcript abundance of *SCF1* in transcription factor mutants compared to AR0387. Error bars represent mean + SD of n=3 or more biological replicates. Significance was assessed by comparing the parental strain to the other groups using student’s t-test or one-way ANOVA with Šidák’s post hoc test or Dunnett’s post hoc test. *p ≤ 0.05; **p ≤ 0.01; ***p ≤ 0.005; ****p<0.0001; ns p > 0.05.

In the AR0387 low adherent strain, we observed that most of these mutants again had no effect on adhesion (Fig. 3C). In striking contrast to the AR0382 high adherence strain, deletion of *EFG1* resulted in a significant increase in adhesion, suggesting that Efg1 is repressing adhesion in AR0387. Consistent with this, *SCF1* expression was increased by 100-fold in the *Δefg1* mutant compared with the AR0387 parent (Fig. 3D). Other deletions, despite a modest increase in *SCF1* expression like in the Δ*wor4* strain, did not impact adhesion, indicating that at least a 100-fold increase in expression of *SCF1* is required for change in adhesion in this otherwise low adherence strain. This is consistent with data we see in Fig. 2C and E where a 5-fold increase in expression of *SCF1* was not sufficient to increase adhesion in the *Δcyc8* mutant but a 190-fold increase resulted in an increase in adhesion in the *Δtcc1* mutant.

Efg1 is a central transcription factor widely studied in *C. albicans* ^33^ and regulates genes involved in white-opaque switching ^44,45^, morphogenesis ^46^, virulence ^47^ and is also known to be downstream of the PKA pathway ^48^. In the AR0382 background, we were able to rescue the adhesion defect by complementation (Fig. 4A). To test whether reduced *SCF1* expression is responsible for the adhesion phenotype in the Δ*efg1* strain, we overexpressed *SCF1* by placing it under the constitutive *TEF1* promoter in the Δ*efg1* background and observed a rescue of the adhesion defect (Fig. 4A) To further probe this relationship, we also constructed double deletion strains in AR0382. Deletion of both *EFG1* and *TUP1* resulted in lower adhesion than the parental strain (Fig. 4B), whereas deletion of both *EFG1* and *TCC1* did not (Fig. 4C). This suggests that the elevated *SCF1* expression seen in the Δ*tup1* mutant depends on Efg1, while Tcc1-driven *SCF1* upregulation can occur independently of Efg1. The single Δ*efg1* mutant in AR0387 (low adherent) strain resulted in an increase in adhesion (Fig. 4D) which was reversed upon complementation (Supplementary Fig S2). However, the Δ*tup1*Δ*efg1* double mutant resulted in decreased adhesion (Fig. 4E). In both strains, we see no relationship between Efg1 and Tcc1 (Fig. 4F). We can make the inference from these data that Efg1 is a transcription factor that regulates expression of *SCF1* and that this is downstream of Tup1, but not Tcc1. However, due to the opposing phenotypes of the Δ*efg1* single deletion in the AR0382 and AR0387 strains, these data also suggest a strain dependent role for this transcription factor.

**Figure 4:**
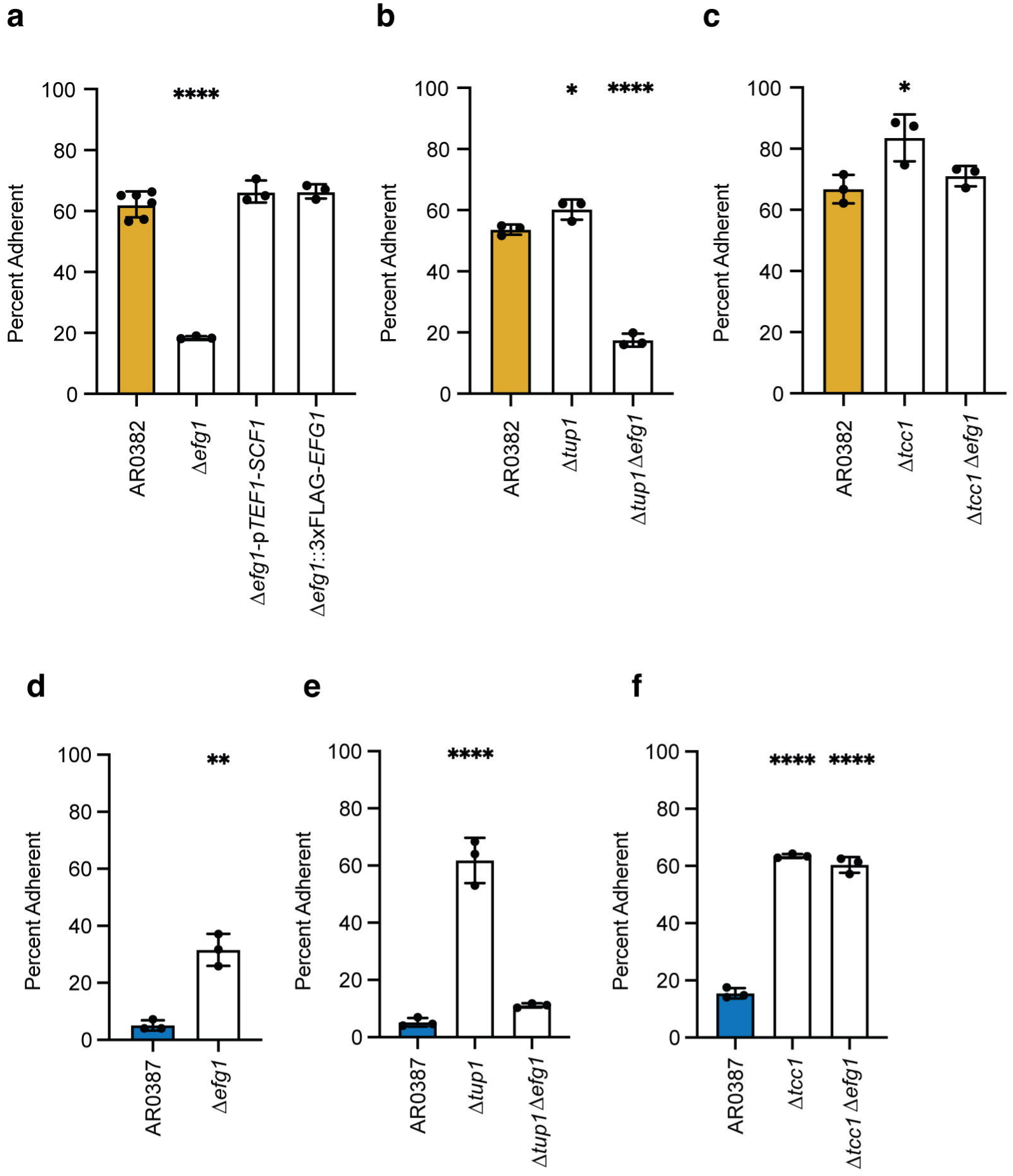
Efg1 function downstream of the Tup1 but not Tcc1. **A,** Overexpression of *SCF1* restores the adhesion defect of the Δ*efg1* mutant background. Complementation with 3X-FLAG tagged Efg1 is functional and does not impact adhesion. **B,** Deletion of Efg1 in Δ*tup1* leads to an adhesion defect in AR0382. **C,** Deletion of Efg1 in Δ*tcc1* does not decrease adhesion in AR0382. **D,** Deletion of Efg1 results in increased adhesion in the AR0387 strain. **E,** Deletion of Efg1 in Δ*tup1* leads to a decrease in adhesion in the low adherence strain AR0387. **F,** Deletion of Efg1 in Δ*tcc1* has no effect on adhesion in AR0387. Error bars represent mean + SD of n=3 or more biological replicates. Significance was assessed by comparing the parental strain to the other groups using student’s t-test or one-way ANOVA with Dunnett’s post hoc test. *p ≤ 0.05; **p ≤ 0.01; ***p ≤ 0.005; ****p<0.0001; ns p > 0.05.

### The cAMP/PKA pathway has strain dependent roles in adhesion regulation in *C. auris*

In *C. albicans*, one model of Efg1 regulation is that it is phosphorylated by the protein kinase A (PKA) to regulate morphogenesis, biofilm formation, hyphae specific genes and adhesins ^33^. The PKA holoenzyme is a tetramer composed of two regulatory and two catalytic subunits. When cytosolic cAMP levels rise, two molecules of cAMP bind to the regulatory subunits, causing it to separate from the catalytic subunits. The catalytic subunits then interact with target proteins to phosphorylate serine or threonine residues. In *C. auris,* the catalytic subunits are encoded by *TPK1* and *TPK2,* while the regulatory subunit is encoded by *BCY1*. Previous work determined that the cAMP/PKA cascade in *C. auris* regulates the expression of multiple effector genes promoting growth; thermotolerance; resistance to stress, disinfectants, and antifungal drugs; and virulence in a systemic murine infection model ^49^. Additionally, our previous work showed that an insertion in *BCY1* reduced adhesion^12^. Therefore, we hypothesized that the PKA pathway might regulate Efg1 activation to induce *SCF1* expression and adhesion in *C. auris*. To test this hypothesis, we first generated individual mutants of the catalytic subunits, *TPK1* and *TPK2,* in the AR0382 high adherent strain and measured adhesion. However, we did not observe a contribution for either of these genes in regulating adhesion (Fig. 5A). Although we observed a 50% reduction in *SCF1* expression in the Δ*tpk1* mutant (Fig. 5B), this was again not sufficient to impact adhesion. This data is consistent with the idea that at least a 95% reduction of *SCF1* expression is needed to result in an adhesion defect in AR0382.

**Figure 5:**
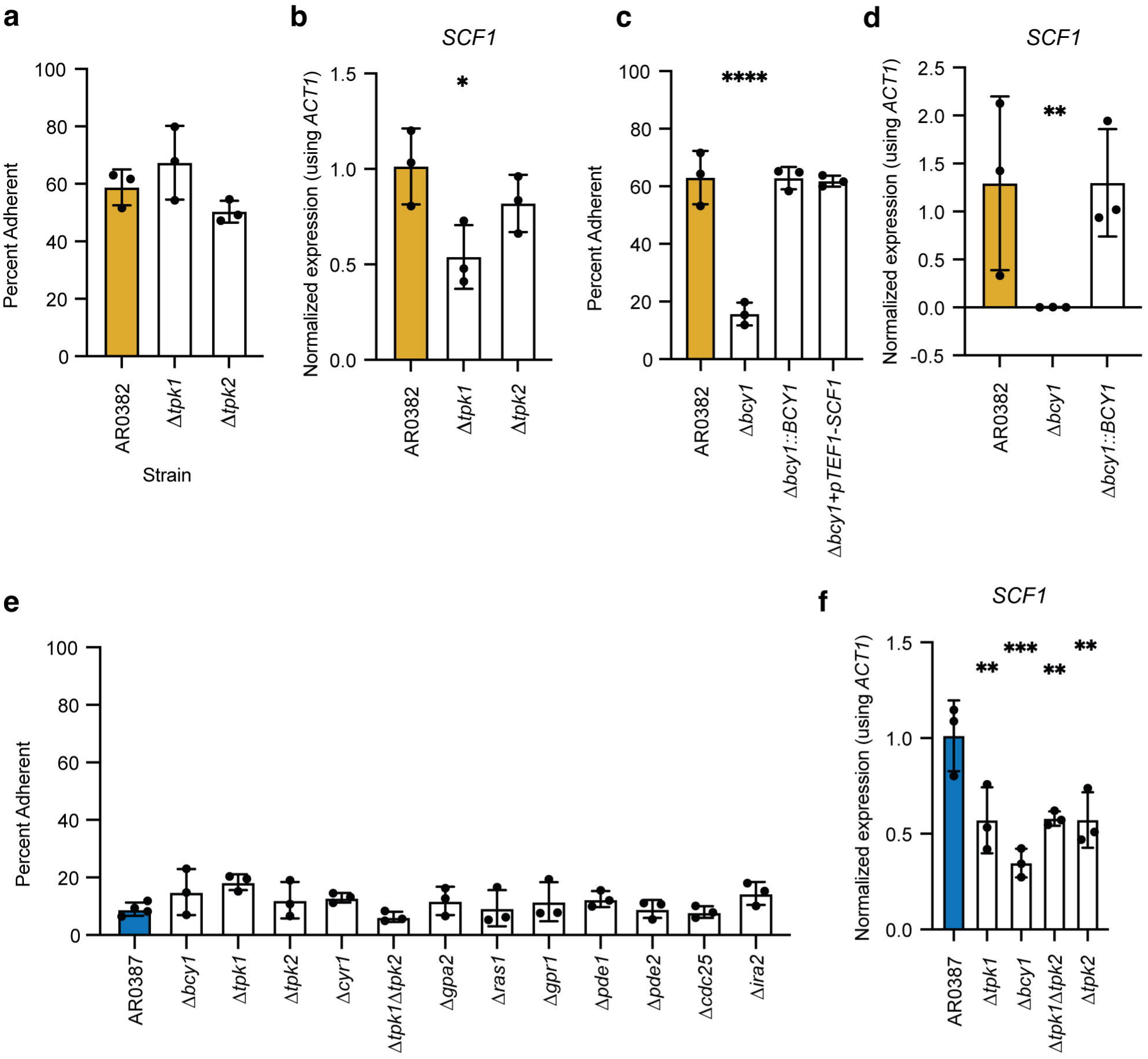
The cAMP/PKA pathway has strain dependent roles in adhesion regulation in *C. auris*. **A,** The catalytic subunits of PKA do not regulate adhesion. Adhesion of Δ*tpk1* and Δ*tpk2* mutants in AR0382 (WT) to polystyrene. **B,** Expression of *SCF1* measured by qRT-PCR in Δ*tpk1*, Δ*tpk2* and AR0382 (WT) relative to actin shows a decrease in the Δ*tpk1* mutant compared with the parent. **C,** Deleting *BCY1* leads to an adhesion defect and overexpression of *SCF1* or complementation of Bcy1 restores the adhesion defect. Adhesion of Δ*bcy1,* Δ*bcy1:BCY1,* Δ*bcy1+*pTEF1*-SCF1* and AR0382 (WT) to polystyrene. **D,** Expression of *SCF1* measured by qRT-PCR in Δ*bcy1*, Δ*bcy1:BCY1* and AR0382 (WT) relative to actin shows a decrease in the Δ*bcy1* mutant compared with the parent. **E,** Components of PKA do not regulate adhesion in AR0387 (WT) to polystyrene. **F,** Expression of *SCF1* measured by qRT-PCR in PKA pathway mutants and AR0387 (WT) relative to actin. Error bars represent mean + SD of n=3 or more biological replicates. Significance was assessed by comparing mutants to AR0382 or AR0387 using one-way ANOVA with Dunnett’s post hoc test. *p ≤ 0.05; **p ≤ 0.01; ***p ≤ 0.005; ****p<0.0001; ns p > 0.05.

We next sought to test if deletion of the regulatory subunit, *BCY1*, would affect adhesion. Deleting *BCY1* led to decreased adhesion, and overexpressing *SCF1* in the Δ*bcy1* mutant rescued the adhesion defect (Fig. 5C). Complementation of the *BCY1* allele also restored adhesion (Fig. 5C). The adhesion defect correlated to a nearly 100% decrease in *SCF1* expression in the Δ*bcy1* mutant (Fig. 5D), suggesting that hyperactivating PKA leads to a reduction in adhesion.

Previous work on the cAMP/PKA cascade in *C. auris* was performed in the AR0387 strain background ^50^; therefore, we used these mutants to examine strain-specific mutant phenotypes. We observed no role for any of the components of the pathway in adhesion in AR0387 (Fig. 5E), including the AR0387 Δ*bcy1* mutant (Fig. 5E). Although we observed a 50% or more reduction in *SCF1* expression in the Δ*bcy1,* Δ*tpk1,* Δ*tpk2* and Δ*tpk1*Δ*tpk2* mutants, this was not sufficient to impact the adhesion of these strains (Fig. 5F), which is consistent with the idea that the baseline low expression levels of *SCF1* in AR0387 does not provide a dynamic range for any further decrease in adhesion.

### Divergence in targets of Efg1 in *C. auris* compared to *C. albicans*

The finding that Efg1 was the only transcription factor ortholog among those tested from *C. albicans* with a significant role in adhesion regulation in *C. auris* led us to hypothesize that Efg1’s function as an adhesin regulator has been preserved across species. We first compared the sequences of Efg1 protein from each species and observed that although domain architecture is conserved, only the DNA binding domain had strong sequence conservation (Fig. 6A).

**Figure 6:**
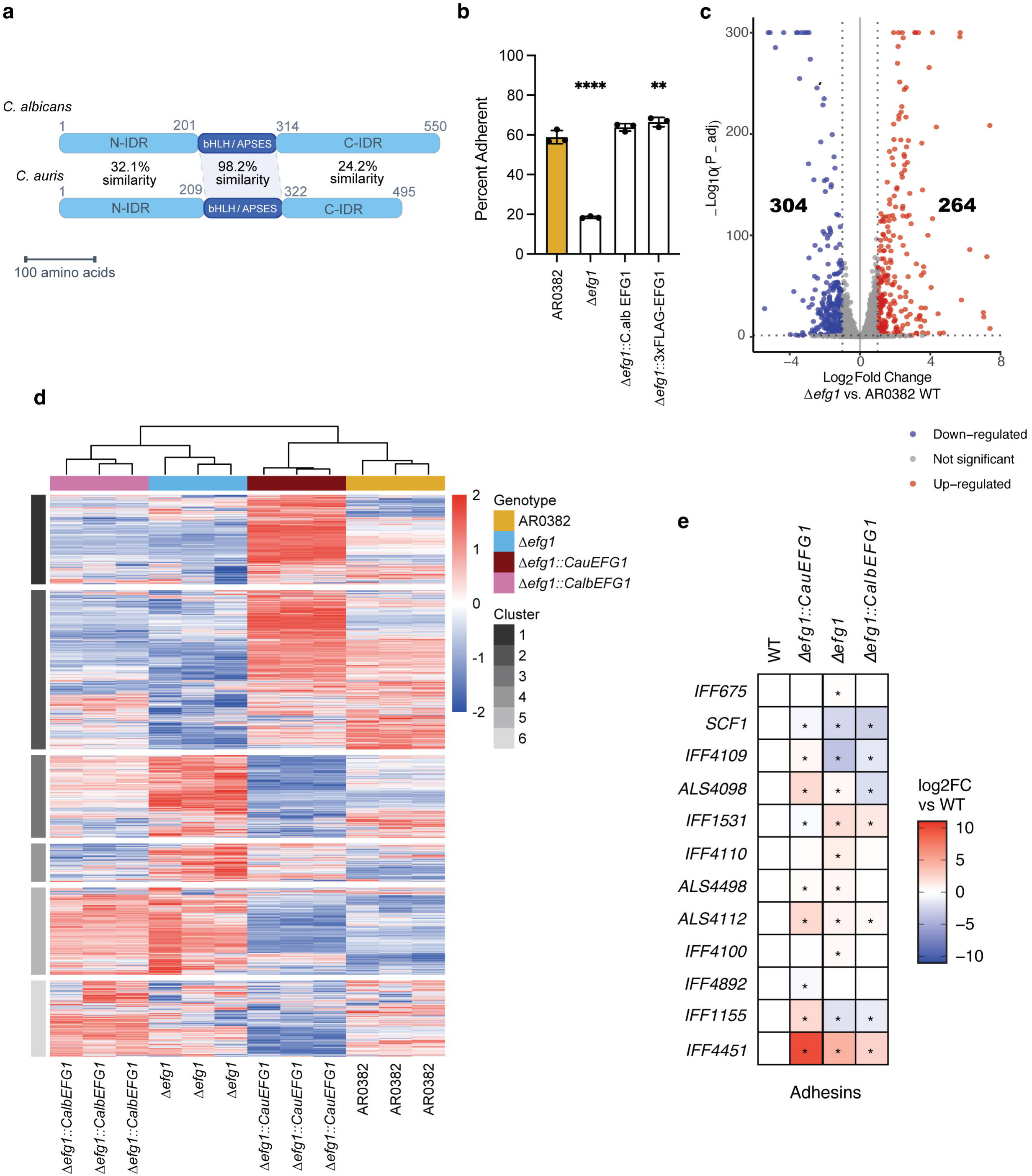
Divergence in targets of Efg1 in *C. auris* compared to *C. albicans.* **A,** *C. auris* Efg1 and *C. albicans* Efg1 have similar gene structure with the DNA binding domains flanked by predicted disordered regions. Similarity calculated by BLOSUM62 alignment**. B,** Complementation of Δ*efg1* with the *C. albicans* Efg1 resulted in a rescue of the adhesion defect. Error bars represent mean + SD of n=3 or more biological replicates. Significance was assessed by comparing AR0382 to the other groups using one-way ANOVA with Dunnett’s post hoc test. **C,** Volcano plot showing differentially expressed genes in Δ*efg1* vs AR0282. **D,** Heatmap of the transcriptome between *C. auris* Efg1 and *C. albicans* Efg1 complements in *C. auris* show little overlap in genes regulated by both proteins. **E.** Heatmap of expression of adhesins**. (C,D,E),** RNA-seq of mutants compared to AR0382 (WT). *p ≤ 0.05; **p ≤ 0.01; ***p ≤ 0.005; ****p<0.0001; ns p > 0.05.

To test for functional equivalence, we generated Efg1 complementation strains in *C. auris* containing either the *C. auris* or the *C. albicans EFG1* allele. We measured adhesion of these strains and observed that the heterologous complementation allele rescued the adhesion defect of the AR0382 Δ*efg1* mutant to the same level as the *C. auris* complementation allele, despite limited sequence conservation outside the DNA-binding domain. (Fig. 6B). Similarly, heterologous complementation of the Δ*efg1* mutant in the AR0387 low adherent strain restores adhesion capacity to wildtype levels (Supplementary Fig. S2). This suggests that the *C. albicans EFG1* allele functionally complements adhesion in *C. auris*.

However, based on findings in (Fig. 2H) where Tcc1 and Tup1 both regulated adhesion but had different regulons, we wanted to assess whether the two Efg1 orthologs restore adhesion through the same transcriptional program. We conducted RNA-seq on AR0382, Δ*efg1,* Δ*efg1*::*C. albicans EFG1,* and Δ*efg1*:: *C. auris EFG1* strains. Deletion of Efg1 in *C. auris* led to loss of expression of 304 genes which include *SCF1* and other adhesins *IFF1155* and *IFF4109* (Fig. 6C,E, Supplementary Table S5). Complementation with *C. auris* Efg1 rescued expression some of the adhesin proteins (Fig. 6E). However, we see that *C. albicans* Efg1 does not rescue the expression of *SCF1, IFF1155* or *IFF4109* (Fig. 6E), despite the rescue of adhesion phenotypes. Global transcriptome comparison revealed that *C. albicans* Efg1 produces a transcriptional profile closely resembling the Δ*efg1* strain rather than wild-type AR0382 or the *C. auris* Efg1 complement (Fig. 6D,E, Supplementary Table S6). Taken together, these data demonstrate that *C. albicans* Efg1 rescues *C. auris* adhesion through an Scf1-independent mechanism, whereas *C. auris* Efg1 mediates adhesion primarily through Scf1.

To determine whether this differential rescue reflects a failure of CalEfg1 to recognize *C. auris* promoters, we scanned the 1kb upstream sequences of all Efg1-regulated genes for the canonical Efg1 DNA binding motif RTGCATRW using FIMO^51^. The Efg1 binding motif was present at equivalent frequency in the promoters of genes rescued by CalEfg1 and those rescued only by CauEfg1 (∼5% in both groups, Fisher’s exact test p = 1.0), suggesting that the difference in clusters cannot be explained by specific Efg1 binding motif. Instead, these data suggest that the transcriptional output of Efg1 depends on protein interactions mediated through its intrinsically disordered regions (IDRs), which recruit cofactors necessary for target gene activation^39,52,53^. This is consistent with the differential role of Efg1 in the two strain backgrounds, suggesting differential interacting partners.

### Efg1 role in pathogenicity in *C. auris*

We next investigated the role of Efg1 in virulence using our systemic infection model ^54^, given that Efg1 regulates *SCF1* expression in *C. auris, SCF1* is important for virulence, and the *efg1*Δ*/*Δ mutant is yeast-locked and avirulent in *C. albicans* ^55^. We observed that infection with the wildtype resulted in 70% mortality (7/10) at the end of the experiment, with a median survival of 12 days, compared with 50% mortality (5/10) and a median survival of 23 days for the Δ*efg1* mutant (Fig. 7A). Although this represents a near-doubling of median survival, the difference did not reach statistical significance (Mantel–Cox log-rank, p = 0.29; hazard ratio 0.52, 95% CI 0.16–1.68). In contrast, kidney fungal burden was significantly reduced in the Δ*efg1* mutant relative to wild type (p = 0.003) (Fig. 7B), indicating that Efg1 contributes to tissue colonization even where the survival difference was not resolved at this cohort size. Together, this demonstrates consequences of deleting *EFG1* are substantially milder in *C. auris* than in *C. albicans*, where *efg1*Δ*/*Δ mutants are avirulent.

**Figure 7:**
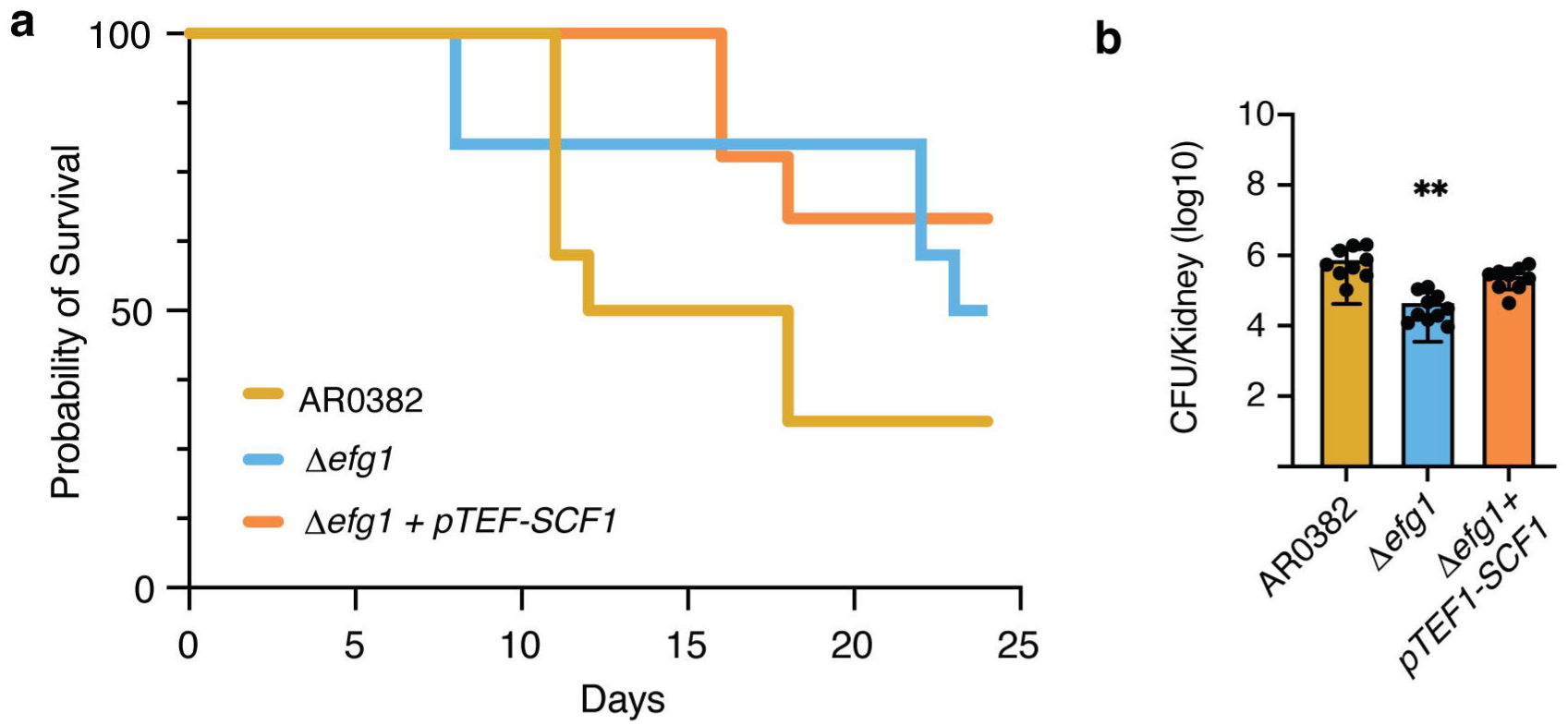
Efg1 contributes to kidney fungal burden through Scf1 but is not required for lethality in *C. auris*. **A,** Survival of mice infected with AR0382 (WT), Δ*efg1*, or Δ*efg1+pTEF1-SCF1*. C57BL/6J mice were infected intravenously with 2.5 × 10 *C. auris* cells and monitored for weight loss and morbidity over 24 days. Mortality was 70% (WT), 50% (Δ*efg1*) and 33% (Δ*efg1+pTEF1-SCF1*); median survival was 12 days, 23 days, and not reached, respectively. Differences in survival were assessed by Mantel–Cox log-rank test and were not statistically significant (WT vs Δ*efg1*, p = 0.29; WT vs Δ*efg1+pTEF1-SCF1*, p = 0.08; three-group comparison, p = 0.20). **B,** Post-mortem kidney fungal burden following systemic infection. Burden was significantly reduced in Δ*efg1* relative to AR0382 (p < 0.05), and was restored to wild-type levels by *SCF1* overexpression (Δ*efg1+pTEF1-SCF1* vs AR0382, ns). Error bars represent mean + SD. Significance assessed by one-way ANOVA with Sidak’s post hoc test.

We then tested whether overexpressing Scf1 would change the virulence of the Δ*efg1* mutant, because we see that loss of Efg1 led to a decrease in Scf1 expression and overexpression of *SCF1* in the AR0387 background was sufficient to increase virulence^12^. Overexpression of *SCF1* in the Δ*efg1* background did not restore virulence toward wild-type levels: mortality was 33% (3/9) and median survival was not reached (Fig. 7A). If anything, this strain trended toward further attenuation relative to wild type (log-rank p = 0.08; hazard ratio 0.31, 95% CI 0.08–1.22), opposite in direction to the effect of *SCF1* overexpression in the AR0387 background. However, the fungal burden was restored to wild-type levels. Scf1-mediated kidney colonization is therefore separable from lethal outcome in this model, and the virulence contribution of Efg1 is not explained by *SCF1* alone. This is consistent with loss of additional Efg1-dependent factors, including other adhesins downregulated in the Δ*efg1* mutant (Fig. 6D,E).

## DISCUSSION

*Candidozyma auris* is an emerging fungal pathogen that causes life-threatening outbreaks in hospitals and skilled nursing facilities worldwide, and one model is that the transmission and colonization are driven by robust attachment of this fungus to both biotic and abiotic surfaces ^12,26,56^. For fungal pathogens, this attachment is frequently mediated by cell surface-exposed proteins known as adhesins, such as those in the conserved ALS and IFF/HYR adhesin families, and *C. auris* also uses Scf1, a novel and *C. auris*-specific adhesin, that is necessary and sufficient for robust attachment. In this study, we investigated the regulation of Scf1 and adhesion in *C. auris* and identified multiple pathways that converge on Scf1 transcriptional regulation. These include the Tup1 and Tcc1 epigenetic repressors, the transcription factor Efg1, and the PKA pathway regulator Bcy1. However, our data on Efg1 and PKA in *C. auris* is more consistent with the recently proposed model from *C. albicans* where direct mutation of putative PKA phosphorylation sites in Efg1 show that the activation of Efg1 is not through phosphorylation of these residues ^43^. Additionally, despite the fact that *C. auris* encodes many orthologs of the canonical adhesion and filamentation regulators from *C. albicans*, these transcription factors do not regulate adhesion in *C. auris*, suggesting a rewiring of the transcriptional regulatory circuits in *C. auris*. As Scf1 is a novel adhesin only found in *C. auris* and the closely related *C. haemulonii* ^12^, its regulation cannot have been inherited from a shared ancestral circuit; what we observe instead is that it has been placed under the control of regulators that are themselves broadly conserved.

Strikingly, we observed that despite the large variation in adhesion between AR0382 and AR0387, only a few regions in the genome had differences in chromatin accessibility. Because the 6 kb upstream of the *SCF1* open reading frame is invariant between these isolates, and because deleting *TUP1* in AR0387 produced broad accessibility changes that did not resemble the AR0382 pattern, the difference is unlikely to be *cis*-encoded at the *SCF1* locus or attributable to Tup1 activity alone. Deleting *TUP1* led to a global change in chromatin accessibility, resulting in an increase expression of other conserved adhesins like *ALS4112* and *IFF4109* in the Δ*tup1* mutant. This likely explains our observation that the increase in adhesion in the Δ*tup1* mutant was not rescued by the deletion of *SCF1 and* emphasizes that the adhesive phenotype is multifactorial.

The observation that some known interactors of Tup1 in *C. albicans* like Cyc8 and Nrg1 do not repress adhesion in *C. auris,* and that known adhesion regulators in *C. albicans* do not regulate adhesion in *C. auris,* suggest that these circuits are rewired. In *C. albicans*, morphogenesis is tightly linked to adhesion, biofilms and virulence, where hyphal cells express virulence factors such as adhesins and proteases aiding in invasion of tissues during infection^27,57^. In contrast, in *C. auris,* the impact of a morphogenic transition on virulence is not clear, with some studies showing strain specific potential to form pseudohyphae in vivo but no true hyphae during infection^29,36^. This apparent decoupling of morphogenesis from adhesion and or virulence might explain why some of the regulatory proteins tested are not important for adhesion in *C. auris.* That Efg1 is the single exception suggests its role in adhesion is separable from its role in morphogenesis, and that this function has been retained in a species where the morphogenetic program is significantly different.

To investigate the mechanistic basis of Efg1 function in *C. auris*, we expressed either *C. auris* Efg1 (CauEfg1) or *C. albicans* Efg1 (CalEfg1) in the Δ*efg1* background and examined transcriptional rescue by RNA-seq. CauEfg1 complementation restored the expression of the majority of Efg1-dependent targets, while CalEfg1 complementation showed markedly limited rescue, failing to restore expression of large gene clusters that responded fully to CauEfg1. Because the Efg1 DNA binding domain is conserved and FIMO scanning showed equivalent TGCAT motif frequency in promoters regardless of rescue status, the failure of CalEfg1 is unlikely to reflect an inability to recognize *C. auris* target promoters. Instead, it suggests that transcriptional output depends on cofactor recruitment mediated through Efg1’s intrinsically disordered regions, which are poorly conserved between *C. albicans* and *C. auris*. IDRs of transcription factors have been shown to mediate species-specific protein-protein interactions that determine target gene selectivity without affecting DNA binding^52^. For Efg1, these domains are involved in phase separation, which can also influence direct binding^52^. We hypothesize that divergence in Efg1’s IDR-mediated protein interfaces, rather than changes in promoter sequences or DNA recognition, underlies the species-specific differences in target gene regulation^39,58^. The same logic may underlie the opposing behavior of Efg1 in AR0382 and AR0387, if the cofactors available to it differ between backgrounds.

Another observation that suggests a rewiring of the regulatory circuits is that deleting the regulatory subunit (*BCY1*) of PKA in the AR0382 high adherent strain led to a decrease in adhesion rather than the expected increase as a negative regulator of Efg1. Studies on the PKA activity in *C. albicans* propose a positive regulation of PKA on adhesin genes^27,44,59,60^; however, data from this study showed that the pathway seems to be acting independently of Efg1, with a strain dependent role in adhesion. The target of the hyperactivated PKA cascade that results in decreased adhesion is still unknown and will need future work to explore the full genetic interaction network.

When examining virulence, we observed that the Δ*efg1* mutant resulted in an increase in median time to death but the attenuation in mortality was not significant; this is in contrast with the strong phenotypes seen for Δ*efg1* mutants in *C. albicans* ^43,55^. Additionally, overexpressing *SCF1* was not sufficient to increase mortality, unlike the overexpression of *SCF1* in the AR0387 background ^12^. These data suggest the potential contribution of other Efg1-regulated genes to virulence, and that the loss of these targets in the Δ*efg1* mutant background is insurmountable by *SCF1* overexpression.

One limitation of this study is that we focused our investigation of the transcriptional regulation of Scf1 through single deletion analysis. As such, we observed no role for Ume6 in adhesion, but a recent study showed that overexpression of Ume6 was sufficient to increase *SCF1* expression and adhesion to polystyrene in a Clade IV strain background ^29^. These together suggest there might be redundancies in the transcriptional regulators that were not captured in our analysis.

Overall, our work bridges the knowledge gap in how *C. auris* regulates adhesion. Newly emerged genes must be incorporated into preexisting regulatory circuits to function properly ^14^, and this incorporation could alter interaction of regulatory proteins including transcription factors necessary for activating gene expression. Studies have provided evidence for how new genes in yeast and *Drosophila* are quickly incorporated into existing gene networks; developing physical interactions with old genes, with some of these new genes becoming new hubs and reshaping those networks ^61–64^. *SCF1* is restricted to *C. auris* and its close relative *C. haemulonii*, yet it has become the dominant determinant of surface attachment in this species, and it is regulated by Tup1, Tcc1 and Efg1, which are broadly conserved transcriptional regulators. Whether *SCF1* acquired its regulatory inputs gradually or captured an existing module intact is a question its evolutionary origins may yet answer. Further investigation of adhesion regulation will increase our understanding of how *C. auris* has evolved to be successful in causing outbreaks, and the extent of rewiring between *C. albicans* and *C. auris*.

## SUPPLEMENTARY FIGURES

**Supplementary Figure 1.**
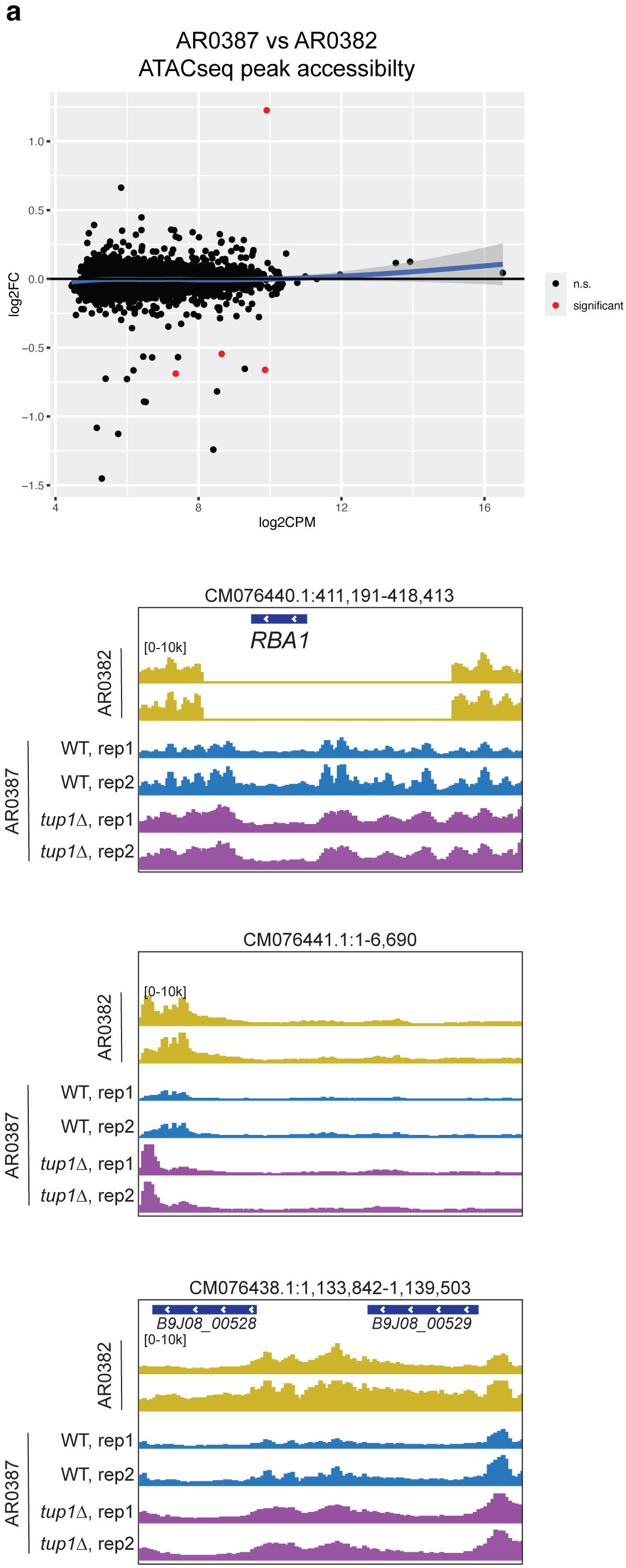
Chromatin accessibility differences at other loci found between AR0382 (yellow peaks), AR0387 (blue peaks) and Δ*tup1* (purple peaks). ATAC-seq comparing chromatin accessibility in strains.

**Supplementary Figure 2.**
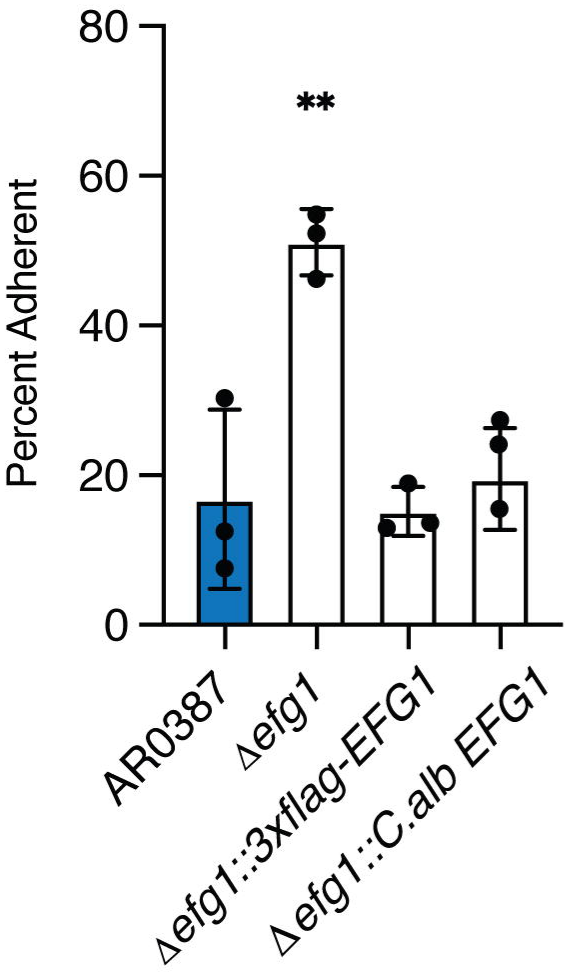
Deletion of Efg1 in AR0387 resulted in an increase in adhesion while complementation of Δ*efg1* with the 3X-FLAG tagged *C. auris* Efg1 or *C. albicans* Efg1 leads to a decrease in adhesion similar to that observed in the low adherence strain AR0387. Error bars represent SD of n=3 three biological replicates. Significance was determined by one-way ANOVA with Šidák’s post hoc test. *p ≤ 0.05; **p ≤ 0.01; ***p ≤ 0.005; ****p<0.0001; ns p > 0.05.

## METHODS

### Strains and culture conditions

Clinical *Candidozyma auris* isolates were obtained through the CDC/FDA Antibiotic Resistant Isolate Bank ^65^. Except where specified, *C. auris* was cultured at 30 °C in YPD with constant shaking. All strains were kept at −80 °C in frozen stocks of 25% glycerol. Strains are listed in Supplementary Table 9.

### Genomic DNA Isolation

Genomic DNA was isolated using a PCA extraction method. Briefly, yeast cells were incubated overnight in liquid YPD at 30°C then centrifuged and resuspended in lysis buffer (2% (v/v) Triton X-100, 1% (w/v) SDS, 100 mM NaCl, 10 mM Tris-Cl, 1 mM EDTA). The cell suspension was disrupted using a bead-beater and released DNA was extracted into PCA and then into chloroform. The resulting DNA was purified by ethanol precipitation and resuspended in water before being treated with RNase A. RNase was heat-inactivated, then extracted DNA was purified by ethanol precipitation and resuspended in water.

### Plasmid and Strain Construction

Cassettes for transformation of *C. auris* were inserted into the multiple cloning site (MCS) of the pUC19 cloning vector. Plasmids were constructed using the NeBuilder® HIFI DNA Assembly Master Mix (NEB #E2621). Competent DH10β E. coli cells (Invitrogen) were transformed and grown on LB plates containing 100 µg/ml ampicillin (Goldbio, Cat No: A-301-25) and incubated at 37°C overnight.

Unless otherwise stated, plasmids for deletion contain plasmid backbone amplified from pTO139 using oTO590-oTO591 and approximately 500 bp regions homologous to the regions immediately upstream and downstream of the genes amplified from *C. auris* genome which flank a NAT fragment amplified from pTO137 using oTO668-oTO874. Plasmids for complementation contain backbone and the ORF for the gene with approximately 500 bp of upstream sequence amplified from *C. auris* genome flanked by the NEO cassette amplified from pTO169 using oTO668-oTO669.

#### pTO208 - CauTO278/CauTO1122

The NAT cassette was flanked by roughly 500 bp regions homologous to the regions immediately upstream and downstream of *RIM101* (B9J08_003060) using oTO857-TO858 and oTO861-oTO862 respectively. The repair cassette was then amplified using oTO18 and oTO19 and transformed into AR0382 to create CauTO278 and into AR0387 to create CauTO1122.

#### pTO243 – CauTO344

The NAT cassette was flanked by approximately 500 bp regions homologous to the regions immediately upstream and downstream of *BCY1* (B9J08_002818) amplified from *C. auris* genomic DNA using oT1061-oTO1067 and oTO1068-oTO1064 respectively. The repair cassette was then amplified using oTO18 and oTO19 and transformed into AR0382 to create CauTO344.

#### pTO244 – CauTO350

The ORF for *BCY1* (B9J08_002818) along with approximately 500 bp of upstream sequence was amplified from *C. auris* genomic DNA using oTO1061-oTO1065. The ADH1 terminator and NEO cassette were amplified from pTO137 using oTO1066-oTO668. Approximately 500 bp homologous to the region immediately downstream of *BCY1* was amplified from *C. auris* genomic DNA using oTO1063-oTO1064. The repair cassette was then amplified using oTO1069 and oTO1070 and transformed into CauTO344 to create CauTO350.

#### pTO254 - CauTO349/CauTO463

The NAT cassette was flanked by roughly 500 bp regions homologous to regions immediately upstream and downstream of *TUP1* (B9J08_001265) amplified from *C. auris* genomic DNA with oTO1170-oTO1171 and oTO1172-oTO1173 respectively. The repair cassette was then amplified using oTO2448 and oTO2449 and transformed into AR0382 to create CauTO463 and into AR0387 to create CauTO349.

#### pTO266 – CauTO395

The plasmid backbone which included 500 bp region homologous to the region immediately upstream of *SCF1* (B9J08_001458), 1000 bp of promoter sequence upstream of CauTEF1 (B9J08_003610) and the first 506 bp of the *SCF1* ORF was amplified from pTO250 using oTO1288-oTO1289. The NEO cassette was amplified from pTO169 using oTO1290-oTO1291. The repair cassette was then amplified using oTO945-oTO1161 and transformed into CauTO344 to create CauTO395.

#### pTO279 – CauTO429

The NAT cassette was flanked by roughly 500 bp regions homologous to regions immediately upstream and downstream of *TPK1* (B9J08_004030) amplified from *C. auris* genomic DNA with oTO1395-oTO1396 and oTO1397-oTO1398 respectively. The repair cassette was then amplified using oTO18 and oTO19 and transformed into AR0382 to create CauTO429.

#### pTO287 – CauTO446

The NEO cassette was flanked by roughly 500 bp regions homologous to regions immediately upstream and downstream of *TPK2* (B9J08_002788) amplified from *C. auris* genomic DNA with oTO1470-oTO1471 and oTO1472-oTO1473 respectively. The repair cassette was then amplified using oTO18 and oTO19 and transformed into AR0382 to create CauTO446.

#### pTO290 - CauTO482

The NEO cassette was flanked by roughly 500 bp regions homologous to the regions immediately upstream and downstream of *SCF1* (B9J08_001458) using oTO879-TO880 and oTO881-oTO882 respectively. The repair cassette was then amplified using oTO18 and oTO19 and transformed into CauTO349 to create CauTO482.

#### pTO269 - CauTO407/CauTO448

The NAT cassette was flanked by roughly 500 bp regions homologous to regions immediately upstream and downstream of *EFG1* (B9J08_002834) amplified from *C. auris* genomic DNA with oTO1313-oTO1314 and oTO1315-oTO1316 respectively. The repair cassette was then amplified using oTO18 and oTO19 and transformed into AR0382 to create CauTO407 and into AR0387 to create CauTO448.

#### pTO286 - CauTO435/CauTO464

The NEO cassette was flanked by roughly 500 bp regions homologous to regions immediately upstream and downstream of *EFG1* (B9J08_002834) amplified from *C. auris* genomic DNA with oTO1313-oTO1314 and oTO1315-oTO1316 respectively. The repair cassette was then amplified using oTO18 and oTO19 and transformed into CauTO349 to create CauTO435 and into CauTO463 to create CauTO464.

#### pTO225 - CauTO272/CauTO1151

The NAT cassette was flanked by roughly 500 bp regions homologous to the regions immediately upstream and downstream of *UME6* (B9J08_000592) using oTO974-oTO975 and oTO972-oTO973 respectively. The repair cassette was then amplified using oTO18 and oTO19 and transformed into AR0382 to create CauTO272 and into AR0387 to create CauTO1151.

#### pTO250 - CauTO511

The 500 bp region homologous to the region immediately upstream of *SCF1* (B9J08_001458) was amplified from *C. auris* genomic DNA using oTO879-oTO1150. The NAT cassette was amplified from pTO137 using oTO668-oTO875. 1000 bp of promoter sequence upstream of CauTEF1 (B9J08_003610) was amplified from *C. auris* genomic DNA using oTO1151-1152. The first 506 bp of the *SCF1* ORF was amplified using oTO1153-oTO1154. The repair cassette was then amplified using oTO945-oTO1161 and transformed into CauTO407 to create CauTO511.

#### pTO270 - CauTO408/CauTO1112

The NAT cassette was flanked by roughly 500 bp regions homologous to the regions immediately upstream and downstream of *CZF1* (B9J08_003772) using oTO1317-oTO 1318 and oTO1319-oTO1320 respectively. The repair cassette was then amplified using oTO18 and oTO19 and transformed into AR0382 to create CauTO408 and into AR0387 to create CauTO1112.

#### pTO277 - CauTO443/CauTO1164

The NAT cassette was flanked by roughly 500 bp regions homologous to the regions immediately upstream and downstream of *FLO8* (B9J08_000401) using oTO1387-oTO1388 and oTO1389-oTO1390 respectively. The repair cassette was then amplified using oTO18 and oTO19 and transformed into AR0382 to create CauTO443 and into AR0387 to create CauTO1164.

#### pTO295 - CauTO682/CauTO1113

The NAT cassette was flanked by roughly 500 bp regions homologous to the regions immediately upstream and downstream of *BRG1*(B9J08_002529) using oTO1571-oTO 1572 and oTO1573-oTO1574 respectively. The repair cassette was then amplified using oTO18 and oTO19 and transformed into AR0382 to create CauTO682 and into AR0387 to create CauTO1113.

#### pTO296 - CauTO648/CauTO1149

The NAT cassette was flanked by roughly 500 bp regions homologous to the regions immediately upstream and downstream of *GFC1* (B9J08_003985) using oTO1575-oTO1576 and oTO1577-oTO1578 respectively. The repair cassette was then amplified using oTO18 and oTO19 and transformed into AR0382 to create CauTO648 and into AR0387 to create CauTO1149.

#### pTO297 - CauTO479/CauTO1114

The NAT cassette was flanked by roughly 500 bp regions homologous to the regions immediately upstream and downstream of *CPH2* (B9J08_001679) using oTO1579-oTO1580 and oTO1581-oTO1582 respectively. The repair cassette was then amplified using oTO18 and oTO19 and transformed into AR0382 to create CauTO479 and into AR0387 to create CauTO1114.

#### pTO298 - CauTO649/CauTO1118

The NAT cassette was flanked by roughly 500 bp regions homologous to the regions immediately upstream and downstream of *WOR1* (B9J08_004027) using oTO1752-oTO1753 and oTO1754-oTO1755 respectively. The repair cassette was then amplified using oTO18 and oTO19 and transformed into AR0382 to create CauTO649 and into AR0387 to create CauTO1118.

#### pTO300 - CauTO647/CauTO1117

The NAT cassette was flanked by roughly 500 bp regions homologous to the regions immediately upstream and downstream of *EFH1* (B9J08_000079) using oTO1774-oTO1775 and oTO1776-oTO 1777 respectively. The repair cassette was then amplified using oTO18 and oTO19 and transformed into AR0382 to create CauTO647 and into AR0387 to create CauTO1117.

#### pTO314 - CauTO698/CauTO699

The NAT cassette was flanked by roughly 500 bp regions homologous to the regions immediately upstream and downstream of *NRG1* (B9J08_005429) using oTO1908-oTO1909 and oTO1910-oTO1911 respectively. The repair cassette was then amplified using oTO18 and oTO19 and transformed into AR0382 to create CauTO698 and into AR0387 to create CauTO699.

#### pTO340 - CauTO573/CauTO578/CauTO951/CauTO954

The NEO cassette was flanked by roughly 500 bp regions homologous to the regions immediately upstream and downstream of *TCC1* (B9J08_001748) using oTO2081-oTO2082 and oTO2083-oTO204 respectively. The repair cassette was then amplified using oTO18 and oTO19 and transformed into AR0382 to create CauTO573; into CauTO407 to create CauTO951; into AR0387 to create CauTO578 and in CauTO448 to create CauTO954.

#### pTO386 - CauTO683/CauTO1116

The NAT cassette was flanked by roughly 500 bp regions homologous to the regions immediately upstream and downstream of *CUP9* (B9J08_004870) using oTO2260-oTO2261 and oTO2262-oTO2263 respectively. The repair cassette was then amplified using oTO18 and oTO19 and transformed into AR0382 to create CauTO683 and into AR0387 to create CauTO1116.

#### pTO388 - CauTO731/CauTO952

The NAT cassette was flanked by roughly 500 bp regions homologous to the regions immediately upstream and downstream of *CYC8* (B9J08_004749) using oTO2276-oTO2277 and oTO2278-oTO2279 respectively. The repair cassette was then amplified using oTO18 and oTO19 and transformed into AR0382 to create CauTO731 and into AR0387 to create CauTO952.

#### pTO393 - CauTO691/CauTO1121

The NAT cassette was flanked by roughly 500 bp regions homologous to the regions immediately upstream and downstream of *MIG1* (B9J08_002219) using oTO2272-oTO2273 and oTO2274-oTO2275 respectively. The repair cassette was then amplified using oTO18 and oTO19 and transformed into AR0382 to create CauTO691 and into AR0387 to create CauTO1121.

#### pTO436 – CauTO816/CauTO1111

The NAT cassette was flanked by roughly 500 bp regions homologous to the regions immediately upstream and downstream of *ROB1* (B9J08_003992) using oTO2764-oTO2765 and oTO2766-oTO2767 respectively. The repair cassette was then amplified using oTO18 and oTO19 and transformed into AR0382 to create CauTO816 and into AR0387 to create CauTO1111.

#### pTO451 - CauTO908/CauTO909

The 500 bp region homologous to the regions immediately upstream and downstream of *C. auris EFG1* (B9J08_002834), ADH1-NEO fragment with the plasmid backbone was amplified from pTO285 using oTO2913-oTO2914. The C. albicans *EFG1* (CR_07890W_A) was amplified from *C. albicans* genomic DNA using oTO2915-oTO2916 respectively. The repair cassette was then amplified using oTO1527 and oTO1528 and transformed into CauTO407 to create CauTO908 and into CauTO448 to create CauTO909.

#### pTO453 - CauTO981

The 500 bp regions homologous to regions immediately upstream and downstream of *TUP1* (B9J08_001265) linked to the plasmid backbone was amplified from pTO254 using oTO2099-oTO2923. The *TUP1* (B9J08_001265) gene was amplified from *C. auris* genomic DNA with oTO2924-oTO2925, and the ADH1-NEO fragment was amplified from pTO285 oTO2926-oTO2927. The repair cassette was then amplified using oTO2448 and oTO2449 and transformed into CauTO463 to create CauTO981.

#### pTO561 – CauTO1070

The 500 bp homologous regions immediately upstream, the *TUP1* (B9J08_001265) gene and the ADH1-NEO fragment was amplified from pTO453 with oTO3503-oTO3504. The episome backbone was amplified from pTO432 with oTO2231-oTO2237. The plasmid was then transformed into CauTO349 to create CauTO1070.

#### pTO471 - CauTO947/CauTO948

All fragments were amplified from pTO434.The 500 bp region homologous to the regions immediately upstream of *C. auris EFG1* (B9J08_002834) with added 3X-FLAG tag was amplified using oTO2988-oTO1313, the C. auris *EFG1* (B9J08_002834) gene was amplified using oTO2738-oTO2987. The ADH1-NEO fragment with the plasmid backbone was amplified from pTO434 using oTO1066-oTO591. The repair cassette was then amplified using oTO1527 and oTO1528 and transformed into CauTO407 to create CauTO947 and into CauTO448 to create CauTO948.

#### pTO454 - CauTO906/CauTO930

The NAT cassette was flanked by roughly 500 bp regions homologous to the regions immediately upstream and downstream of *WOR4* (B9J08_004135) using oTO2945-oTO2946 and oTO2947-oTO2948 respectively. The repair cassette was then amplified using oTO2945 and oTO2948 and transformed into AR0382 to create CauTO906 and into AR0387 to create CauTO930.

AR0387 cAMP/PKA mutants Δ*bcy1,* Δ*tpk1,* Δ*tpk2,* Δ*cyr1,* Δ*tpk1*Δ*tpk2,* Δ*gpa2,* Δ*ras1,* Δ*gpr1,* Δ*pde1,* Δ*pde2,* Δ*cdc25* and Δ*ira2* were a gift from the Bahn lab^49,50^.

Oligonucleotide and plasmid lists are in Supplementary Tables 7 and 8.

### Candidozyma auris Transformation

*C. auris* transformation was performed using a transient-Cas9 expression approach as described previously ^12,66^ with minor modifications. For repair cassettes encoding the NEO marker, cells were selected on YPD + 1 mg/mL G418. For repair cassettes encoding the NAT marker, cells were selected on YPD + 100 µg/ml nourseothricin. All transformation plates were incubated at 30 °C for 2-3 days.

### Dispersed Surface Flow Cytometry Adhesion Assay

Adhesion to polystyrene was assessed using a previously established flow cytometric assay to measure the proportion of a population of cells able to attach to dispersed polystyrene surfaces in one hour^12,67^.

### RNA Extraction

RNA extraction was performed using a formamide extraction method ^68^ as described previously ^12^ with no modifications.

### RT-qPCR

cDNA generation and qPCR reactions were performed as previously described ^12^ with minor modifications. Primers specific to target genes were designed using NCBI primer blast ^69^ with the *C. auris* B8441 assembly (NCBI GCA_002759435.3) as a reference. The *C. auris ACT1* was used as a housekeeping gene with oTO359 and oTO360.

### RNA-sequencing

Purified RNA from cells cultured to stationary phase in YPD at 30°C was sequenced by SeqCenter (Pittsburgh PA USA) for the Δ*tup1,* Δ*tcc1,* and their AR0387 controls, using stranded total RNA prep ligation and Ribo-Zero ribosome depletion, and by Plasmidsaurus (Louisville KY USA) for the Δ*efg1,* Δ*efg1+CauEFG1,* Δ*efg1+CalbEFG1* mutants and AR0382 control strains using polyT priming to enrich for mRNA transcripts.

### RNA-sequencing analysis (SeqCenter)

Reads were first assessed for quality using FastQC ^70^, before mapping to the *C. auris* B8441 reference transcriptome (NCBI GCA_002759435.3) and quantified using kallisto v0.52 ^71^. Transcript-level abundances were imported and summarized to the gene level using tximport. Differential expression was assessed using DESeq2^72^, where genes with an absolute log2 fold change > 1 and an adjusted p-value less than 0.05 are considered differentially expressed.

### RNA-sequencing analysis (Plasmidsaurus)

Read quality was assessed with fastp v1.4.0^73^; reads with more than 40% of bases below Phred 15 or shorter than 25 bp were discarded, and the quality of the filtered reads was confirmed with FastQC v0.12.1. Filtered reads were aligned to the C. auris B8441 reference genome (GCA_002759435.3) with STAR v2.7.11a^74^, allowing up to 10 multimapping loci and filtering alignments by splice-junction support (--outFilterType BySJout); STAR output coordinate-sorted BAM files, which were indexed with samtools v1.21^75^. For libraries sequenced by Plasmidsaurus, reads were deduplicated by UMI with UMICollapse v1.1.0^76^ using the directional clustering algorithm. Gene-level counts were generated with featureCounts (Subread v2.0.3^77^) in forward-stranded mode, counting reads that overlapped exon features of the B8441 [V3] annotation and summarizing them by gene_id. Following featureCounts defaults, reads that mapped to multiple loci or overlapped more than one gene were not counted. Genes with fewer than 10 total reads across all samples were removed, and differential expression between groups was tested with DESeq2 v1.52.0^72^, using Benjamini–Hochberg correction; genes with adjusted p < 0.05 and |log2 fold change| ≥ 1 were considered differentially expressed. Gene Ontology (Biological Process) enrichment of up- and down-regulated genes was tested with a hypergeometric test in clusterProfiler v4.20.0 (enricher), using CandidaGenomeDatabase^78^ GO annotations propagated to parent terms, all genes tested by DESeq2 in each comparison as the background, and Benjamini–Hochberg correction (adjusted p < 0.05).

### ATAC-sequencing

*C. auris* spheroplasting and library construction were performed as detailed in previous work ^79^. In brief, *C. auris* spheroplasts, were prepared from logarithmically growing cultures, washed with ice cold water, prepared for digestion in buffer 1 (100mM Tris pH 9.4, 10mM DTT, 5-minute incubation at 30°C) and digested in cold zymolyase buffer 2 (DPBS, 1 M sorbitol, 1.5 U zymolyase [Zymo E100])). Spheroplasts were then washed several times in cold sorbitol and further processed according to the ActiveMotif ATAC-seq kit (#53150) method. Prepared ATACseq libraries were sequenced on an Element AVITI24 at the University of Michigan Advanced Genomics Core.

ATACseq analysis was performed as previously described ^79^. FastQC^70^ was used to assess quality of sequencing and the Burrows-Wheeler Aligner (BWA) MEM was used for alignment to the *C. auris* B8441.v3 genome ^80,81^. Bedgraph coverage files were created using Deeptools bamcoverage ^82^. Peaks were identified using MACS3 ^83^. Differential accessibility of identified peaks were processed using the csaw pipeline ^84^. ATACseq for AR0382 was previously published under accession number GSE336619 ^79^. Raw and processed data for all other strains in this study are deposited in GEO under the accession number GSE358883.

### Efg1 conservation

Protein sequences for both *C. auris* and *C. albicans* Efg1 were taken from candida genome database (https://www.candidagenome.org)^78^, and scanned for domains using the InterProScan tool in InterPro (https://www.ebi.ac.uk/interpro)^85^ with the default settings and filters and BLOSUM62 alignment for similarity analysis.

### Virulence

All animal experiments were performed in accordance with approved protocols by the University of Michigan under protocol PRO00012766. Virulence of Efg1 mutants was assessed in immunocompetent mice as described previously ^54^, with minor modifications. *C. auris* from stationary-phase cultures of AR0382 (WT), Δ*efg1,* or Δ*efg1-pTEF1SCF1* was pelleted by centrifugation (5,000 rpm for 5 min), washed once with sterile PBS, and resuspended in sterile PBS for infection. Immunocompetent 8-week-old female C57BL/6J mice were infected intravenously with 2.5 × 10^7^ *C. auris* cells via retro-orbital injection in 100 µL volume. Immediately following infection, mice were monitored for onset of disease symptoms for several hours initially, then daily over the course of 24 days. Mice were sacrificed at a humane endpoint defined as loss of 20% of initial body weight, or when severe disease symptoms were observed, such as unresponsiveness and labored breathing, or severe neurological symptoms.

### Statistics and Reproducibility

Statistical analyses were performed using GraphPad Prism software. Unless otherwise specified, experiments were performed in three independent biological replicates and data are presented as means ± standard deviation, with each point representing individual biological replicates. Statistically significant differences were calculated using student’s t-test or one-way ANOVA with Šidák’s post hoc test or Dunnett’s post hoc test for multiple comparisons. Differences in survival analysis were determined using a Mantel-Cox log-rank test. *p ≤ 0.05; **p ≤ 0.01; ***p ≤ 0.005; ****p<0.0001; ns p > 0.05.

## ACKNOWLEDGEMENTS

All of the cAMP/PKA mutants in the AR0387/B8441 background were a gift from the Bahn lab.

